# Systematic 360-fold downsizing of a 20-Mb chromosomal locus in human cells

**DOI:** 10.64898/2026.12.04.770914

**Authors:** Taichi Akase, Hikaru Kurasawa, Narumasa Endo, Rintaro Ueda, Hinata Hashimoto, Yuta Matsuura, Riho Yamane, Shota Yamazaki, Hitoyoshi Yamashita, Tomoyuki Ohno, Yasunori Aizawa

## Abstract

Genome downsizing offers a powerful strategy to decipher genetic redundancy and advance rational cell engineering^1–5^, yet scaling this approach to the human genome has remained challenging due to its sheer size, vast non-coding landscape, and regulatory complexity^6–9^. Here we established a systematic framework for megabase-scale genome downsizing to achieve a 360-fold reduction of a 20-megabase (20-Mb) locus containing 109 protein-coding genes on the hemizygous chromosome X in human HCT116 cells. Our newly developed Dynamic Evaluation of Genome Essentiality for Cell Survival (DEGES) assay identified five essential loci and six intervening or flanking dispensable regions, whose dispensability was confirmed by isolating clonal deletion lines for each interval. Systematic streamlining of these five loci revealed that intronic sequences are indispensable for transcription under native promoters, yielding miniaturized essential gene cassettes (miniECs) with ∼1-kb mini-introns. Integrating a 55-kb cluster of these five cassettes arranged in tandem at a landing pad rescued deletion of the entire 20-Mb region, eliminating 104 genes and extensive intervening sequence while maintaining cell viability. Together, our work provides an experimental blueprint for genome downsizing to guide large-scale human genome rewriting, accelerating the rational design of next-generation therapeutic and engineered human cells^6,10^.

## Introduction

Over the course of evolution, the expansion of gene networks has endowed living systems with genetic redundancy and robustness^11–13^. Genome downsizing offers an experimental approach to reversing this evolutionary trajectory, dissecting genetic redundancy and uncovering the core architecture of gene networks^3–5^. Although genome downsizing has been attempted across several bacterial species^2,4,14,15^ and more recently explored in budding yeast^16^, pioneering minimization studies in Mycoplasma have come closest to the minimal state. These efforts culminated in JCVI-syn3.0, a synthetic *Mycoplasma mycoides* cell capable of self-replication under laboratory conditions with just 473 genes^1^, and its refined derivative JCVI-syn3A (493 genes), which exhibits robust growth and normal cell morphology^17^, establishing key benchmarks for minimal cellular systems.

In higher eukaryotes such as humans, however, the cellular landscape differs fundamentally. Because multicellular organisms combine expanded gene families with lineage-specific gene repertoires that underlie complex developmental and tissue-specific roles, their gene networks exhibit greater expansion and functional redundancy among paralogues than those of unicellular microbes^18–20^. Given that the human genome encodes several-fold more genes than typical bacteria, this extensive redundancy might allow the removal of a vast number of genes. Whether such reduction would converge on a core repertoire akin to that of bacterial minimal genomes, or instead be constrained by the human cell chassis itself, remains an open question. Moreover, whereas bacterial genome downsizing centers on which genes remain, downsizing higher eukaryotic genomes raises an equally critical question: which non-coding sequences need to remain? In a typical bacterium, 85–90% of the genome encodes proteins^21^, whereas only 1–2% of a mammalian genome is protein-coding, leaving more than 98% as non-coding sequence^22^. Although megabase-scale deletions of certain gene deserts were tolerated during mouse development^23^, other sub-megabase-scale gene-desert deletions resulted in lethality^24^, and individually dispensable developmental enhancers proved essential when removed in combination^25^. While organismal development imposes additional tissue- and stage-specific regulatory demands beyond those required for cell-autonomous proliferation, how much of the biochemically active non-coding genome is actually required even for baseline viability in cultured human cells remains poorly defined^26^. Intensively streamlining a defined megabase-scale genomic locus in human cells, encompassing both coding and non-coding sequences, provides a tractable first step toward establishing the technologies and design principles for large-scale human genome downsizing and rewriting.

Here we establish a systematic framework for genome downsizing in cultured human cells by targeting a representative 20-megabase (20-Mb) locus (∼0.6% of the human genome, containing 109 protein-coding genes) on the hemizygous X chromosome. We first applied our newly developed Dynamic Evaluation of Genome Essentiality for Cell Survival (DEGES) assay to screen the entire region, pinpointing five essential loci and verifying six dispensable intervening and flanking regions via clonal deletion. We then refactored these essential loci to remove dispensable non-coding sequences while preserving essential introns, assembling the resulting core elements into miniaturized cassettes capable of rescuing complete deletion of the 20-Mb locus. This framework for megabase-scale human genome engineering provides a practical roadmap for large-scale genome rewriting and rational engineering of cultured human cells.

## Results

### Mapping essential loci across 20 Mb

As a model cell system, we selected the male colorectal cancer cell line HCT116, which maintains a stable near-diploid karyotype and a single copy of the X chromosome. The monoallelic nature of the X chromosome provides an ideal platform for systematically assessing the phenotypic consequences of large-scale genomic deletions without diploid redundancy. Within this chromosome, we targeted a 20-megabase (20-Mb) locus spanning Xq26.1–q28 (chrX:130,000,001–150,000,000, GRCh38/hg38) for systematic downsizing (Fig. 1a). This locus encompasses 109 GENCODE protein-coding genes, alongside 115 pseudogenes, 96 long non-coding RNA genes and 69 short non-coding RNA genes, including 38 microRNAs (Extended Data Table 1 and Supplementary Table 1)^27^. Repetitive elements dominate the non-coding landscape of this region, accounting for 62.3% (12,433,456 bp) including 34.9% and 10.5% of LINE and SINE, respectively (Extended Data Table 2 and Supplementary Table 2). RNA sequencing (RNA-seq) analysis indicated active transcription of 33 protein-coding genes in HCT116 cells used in this study (Supplementary Table 1). Based on these structural and functional features, we focused on this 20-Mb locus to develop and validate our strategy for megabase-scale human genome downsizing.

**Fig. 1.**
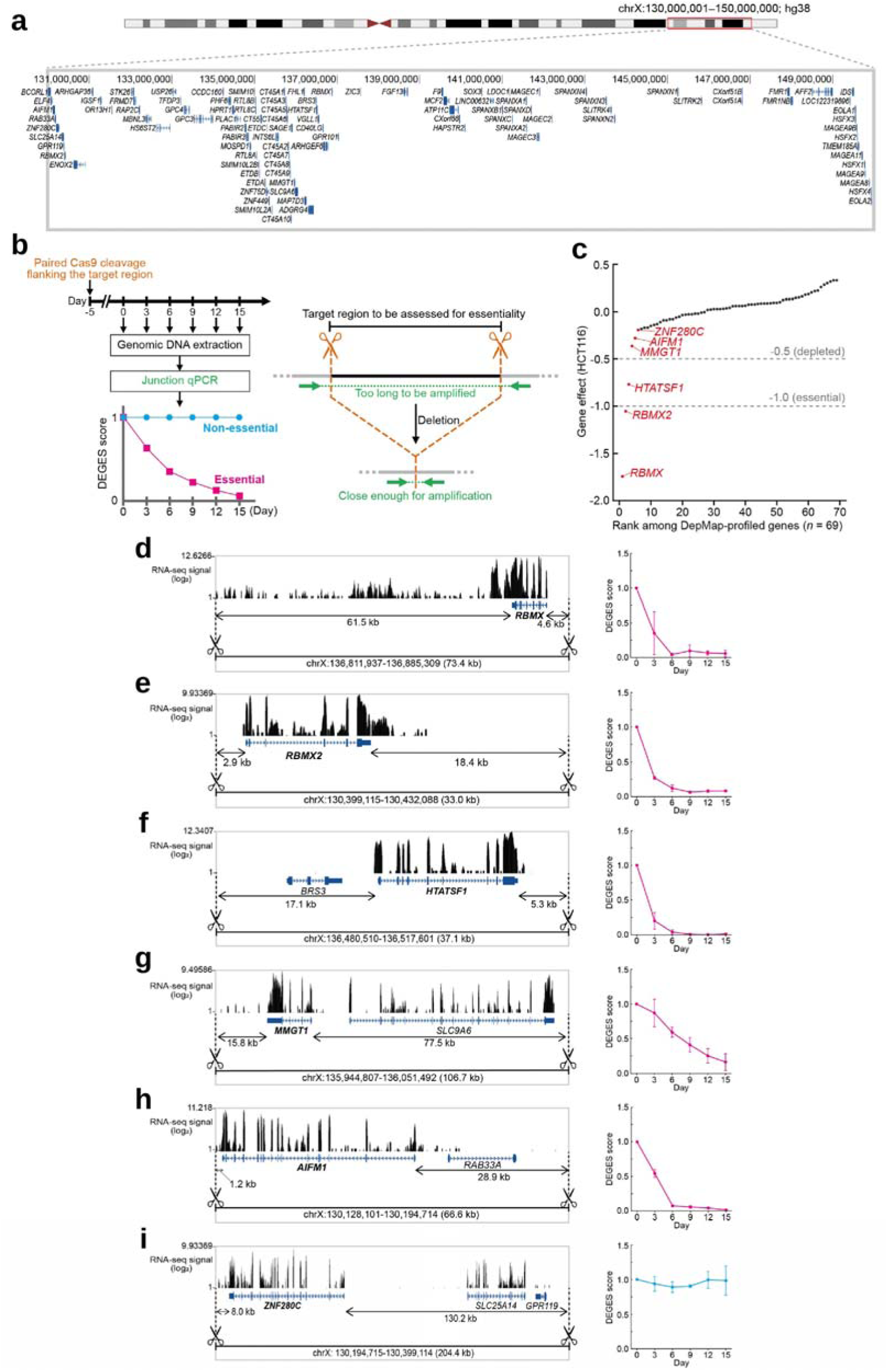
Systematic mapping of genomic essentiality across a 20-Mb region of human chromosome X. **a**, Overview of the target 20-Mb region on chromosome X (chrX:130,000,001–150,000,000; hg38). Genes represented by MANE Select transcripts within the region are shown. **b**, Schematic of the Dynamic Evaluation of Genome Essentiality for Cell Survival (DEGES) assay. Left, the relative abundance of the deletion junction (DEGES score), reflecting the relative abundance of cells carrying a defined genomic deletion, is monitored over time by junction-specific qPCR. Right, qPCR primers are positioned on opposite sides of the target region and are too widely separated to generate an amplicon before deletion. Paired sgRNA/Cas9 cleavage at the boundaries of the target region brings the primer sites into close proximity upon deletion-junction formation, enabling selective qPCR detection of deletion-bearing cells. Depletion of these cells results in a progressive decrease in the DEGES score. **c**, Ranked CRISPR gene effect scores for 69 protein-coding genes within the target 20-Mb region for which DepMap data were available. The six genes with the lowest gene effect scores are highlighted in red. **d–i**, DEGES analysis of genomic regions containing the six top-ranked candidate essential genes identified in c: d, *RBMX*; e, *RBMX2*; f, *HTATSF1*; g, *MMGT1*; h, *AIFM1*; i, *ZNF280C*. For each panel, the target gene, RNA-seq read-coverage track [log (read coverage + 1)], paired sgRNA/Cas9 cleavage sites flanking the region, and the distances between the target gene and each cleavage site are shown on the left; scissors indicate sgRNA/Cas9 cleavage sites. Temporal changes in the DEGES score are shown on the right. Points represent mean values, and error bars indicate s.d. (*n* = 3 independent biological replicates).

In order to map essential elements across the 20-Mb locus, we developed the DEGES assay (Fig. 1b). In this approach, paired Cas9–guide RNA (gRNA) complexes introduce double-strand breaks flanking a defined target segment at day −5, generating a large deletion in a subpopulation of cells. Genomic DNA is subsequently isolated from cell aliquots collected every 3 days from day 0 to day 15, and the relative abundance of deletion-bearing cells is quantified by junctional quantitative PCR (qPCR) using primers positioned outside the deleted interval. Specific PCR amplification occurs exclusively across the newly formed deletion junction, where the flanking primer sites are brought into close proximity, while the intact locus is too long to be amplified under standard extension conditions. Normalizing these junctional qPCR measurements to day 0 (set to 1.0) yields a quantitative trajectory, defined as the DEGES score, designed to reflect cell fitness. The score scales continuously with the essentiality of the excised segment, remaining near 1.0 when deletion is well tolerated, decreasing progressively as fitness defects emerge, and approaching zero when the interval is strictly essential.

To prioritize candidate essential loci for initial validation by DEGES, we queried gene effect scores in HCT116 cells from the Cancer Dependency Map (DepMap) project (Fig. 1c and Supplementary Table 3)^28,29^. By standard DepMap benchmarks, scores below −0.5 indicate growth inhibition, whereas scores below −1.0 indicate severe lethality. Within the 20-Mb target region, three genes fell below the −0.5 threshold. To also capture genes with potential moderate fitness effects, we selected the top six genes with the lowest gene effect scores (*RBMX*, *RBMX2*, *HTATSF1*, *MMGT1*, *AIFM1*, and *ZNF280C*). Because the quantitative fidelity of DEGES relies strictly on designing highly specific gRNAs and flanking PCR primers, confining deletions strictly to single genes is not always feasible. Consequently, for four of these candidates (*HTATSF1*, *AIFM1*, *MMGT1*, and *ZNF280C*), we designed deletions that also encompassed adjacent genes (*BRS3*, *RAB33A*, *SLC9A6*, and *SLC25A14*/*GPR119*, respectively). The DEGES scores for the top five candidate loci declined to near zero by day 15 (Fig. 1d–h), confirming their essentiality for cell viability, whereas the score for the *ZNF280C*-encompassing deletion remained near 1.0 throughout the 15-day time course (Fig. 1i), suggesting that *ZNF280C*/*SLC25A14*/*GPR119*-containing region is non-essential in HCT116.

### Inter-essential regions are dispensable

We next investigated whether the genomic intervals flanked by or lying outside these five essential genes, which were termed inter-essential-gene (IEG) regions (IEG#1–IEG#6), harbor elements required for cell viability (Fig. 2a–e). Because IEG#2 (flanked by *AIFM1* and *RBMX2*) had already been evaluated alongside *ZNF280C* and shown to be dispensable (Fig. 1i), we assessed the remaining five IEG regions using the DEGES assay. These IEG intervals contain actively transcribed genes and could also harbor distal enhancers or other *cis*-regulatory elements governing neighboring essential genes. In practice, DEGES scores across all five tested regions remained well above 0.5 throughout the 15-day time course, indicating that none of these intervals harbor sequences required for cell survival (Fig. 2a–e). Notably, even multi-megabase intervals encompassing dozens of genes—specifically IEG#3 (5.5 Mb, 47 genes) and IEG#6 (13.1 Mb, 44 genes)—tolerated simultaneous, single-step excision without overt loss of cell viability.

**Fig. 2.**
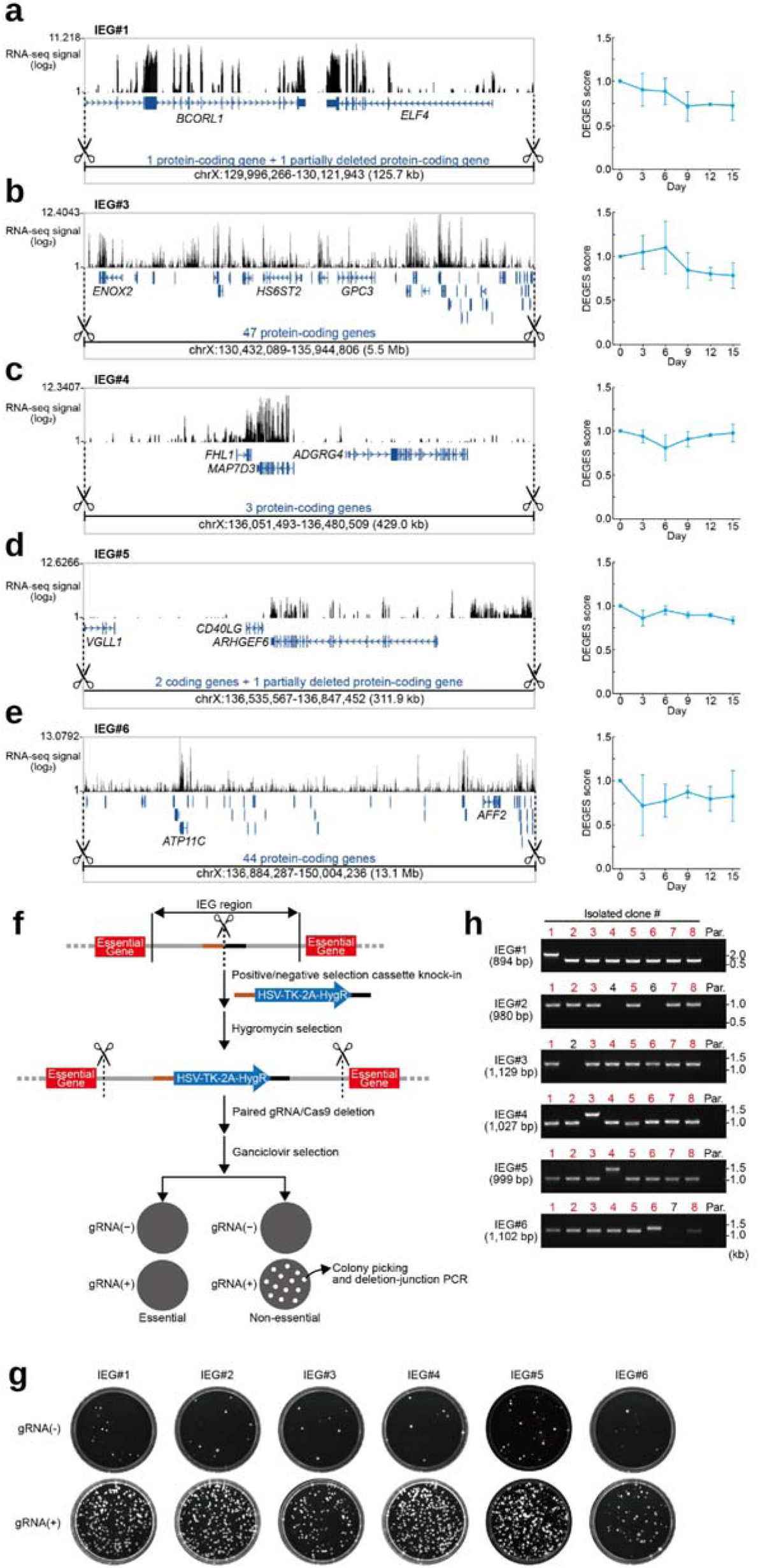
Systematic evaluation and deletion of inter-essential-gene regions within the 20-Mb chromosome X locus. **a–e**, DEGES analysis of IEG#1 and IEG#3–IEG#6, defined between the essential loci identified in Fig. 1. For each region, protein-coding genes, RNA-seq read-coverage tracks [log (read coverage + 1)], and paired sgRNA/Cas9 cleavage sites flanking the region are shown on the left; scissors indicate cleavage sites, and the number of protein-coding genes within each IEG region is indicated. Temporal changes in the DEGES score are shown on the right. Points represent mean values, and error bars indicate s.d. (*n* = 3 independent biological replicates). **f**, Schematic of the positive/negative selection-assisted IEG deletion strategy (shown for an internal IEG flanked by two essential genes). A positive/negative selection cassette encoding HSV-TK and HygR separated by a 2A ribosome-skipping peptide was first knocked into the IEG region, followed by hygromycin selection. Paired sgRNA/Cas9 cleavage was then used to delete the IEG region, including the selection cassette, and cells were subjected to ganciclovir (GCV) selection. Cells retaining HSV-TK were eliminated by GCV. Colonies formed only when sgRNA/Cas9-mediated deletion removed the HSV-TK cassette and cells could tolerate loss of the target region; surviving colonies were then isolated and analyzed by deletion-junction PCR. **g**, Colony formation following positive/negative selection-assisted deletion of IEG#1–IEG#6. sgRNA-negative and sgRNA-positive conditions are shown in the upper and lower rows, respectively. **h**, Deletion-junction PCR analysis of eight isolated colonies for each IEG. The expected PCR product size is indicated for each IEG. Par., parental HCT116 cells included as a negative control. Clones carrying the expected deletion junction are highlighted in red.

To confirm the dispensability of all six IEG regions, we sought to isolate clonal cell lines harboring individual IEG deletions (Fig. 2f). We first integrated a positive/negative dual-selection cassette encoding herpes simplex virus thymidine kinase and hygromycin resistance (HSV-TK-T2A-HygR), flanked by homology arms, into the interior of each IEG locus via CRISPR/Cas9-mediated homologous recombination, followed by hygromycin selection. Subsequent excision of each IEG region by paired gRNAs, followed by ganciclovir selection against HSV-TK, yielded robust colony formation across all six IEG deletions compared with gRNA (−) controls (Fig. 2g). Junctional PCR confirmed the intended deletion in most of the eight surviving clones per locus, and Sanger sequencing of two representative clones verified precise excision junctions in both isolates for each IEG region (Fig. 2h and Extended Data Fig. 1). Together, these clonal isolation experiments validate the DEGES results, demonstrating that even multi-megabase intervals containing more than 40 genes can be excised at the clonal level without compromising cell viability.

### Intron-shortened cassettes sustain expression

Next, we aimed to define miniaturized essential gene cassette (miniEC) structures for the five essential gene loci capable of maintaining expression levels comparable to those from their endogenous loci (Extended Data Table 3). As noted above, due to the constraints of designing highly specific gRNAs and flanking PCR primers for the DEGES assay, the essential segments delineated in Fig. 1d–h encompassed substantial genomic sequences upstream and downstream of the transcribed units. Furthermore, all five essential genes contain introns, representing additional non-coding sequences that we targeted for downsizing. To test whether these sequences could be dispensed with, we systematically designed and tested compact miniEC constructs.

To guide the rational design of miniECs, we initially examined the sizes of human essential genes genome-wide using DepMap data (defining genes with a gene effect score below −0.20 as essential in HCT116, based on Fig. 1h, i)^28^. Comparing essential and non-essential genes from MANE Select transcripts^30^ revealed that essential genes possess significantly shorter exons and introns (Fig. 3a), consistent with previous reports^31,32^. This compact architecture indicates that essential genes have experienced strong purifying selection against sequence expansion that could perturb transcription. This evolutionary constraint implies that their already-compact introns might be refractory to further shortening, while raising the possibility that the basal expression of essential genes relies primarily on proximal regulatory elements rather than distal enhancers. Guided by these evolutionary insights, we formulated a downsizing strategy that minimizes flanking boundaries while systematically varying intron retention and length.

**Fig. 3.**
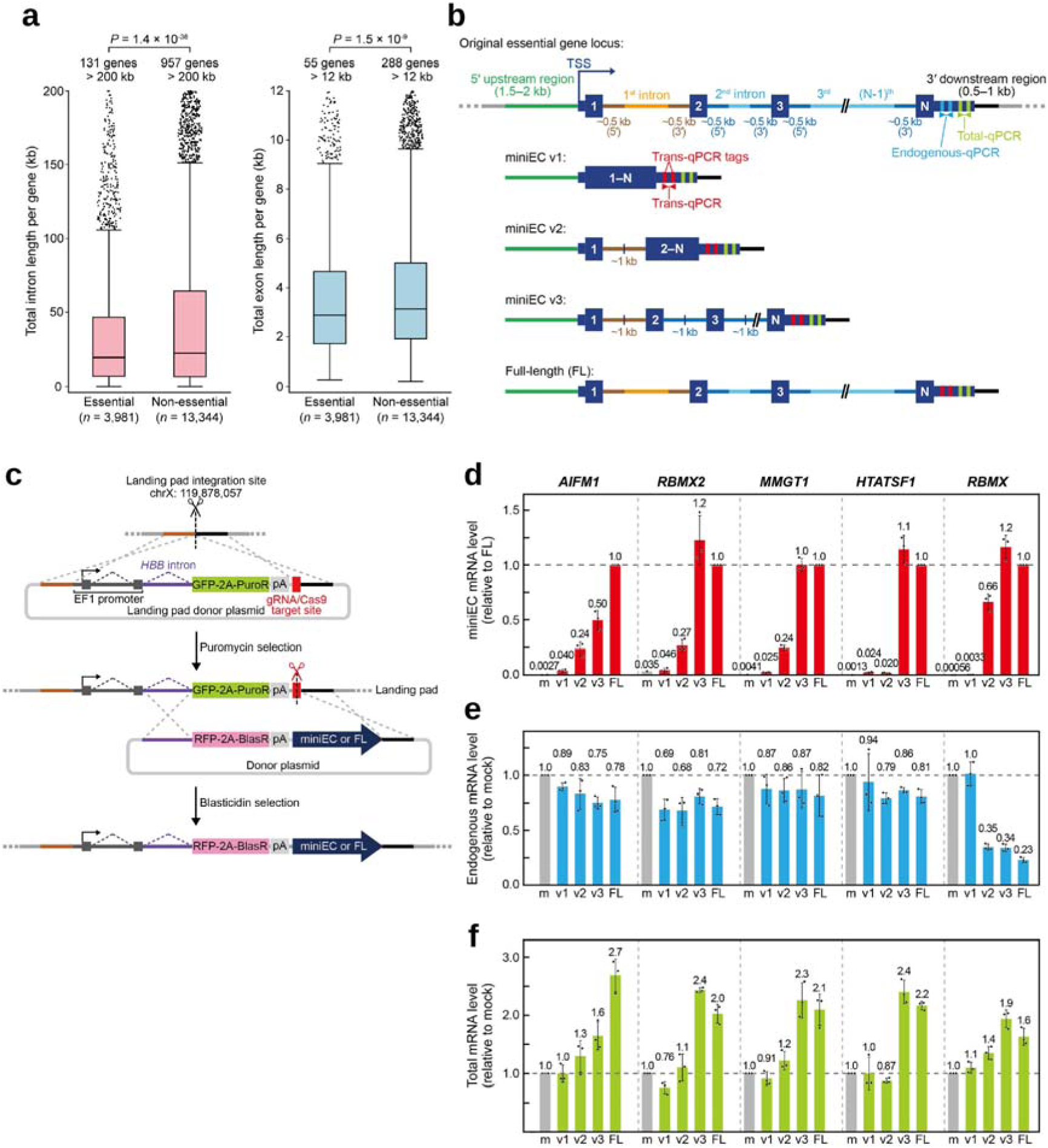
Design, integration and transcriptional evaluation of miniaturized essential gene cassettes. **a**, Genes with a MANE Select transcript and HCT116 gene effect score were classified as essential (gene effect < −0.20; *n* = 3,981) or non-essential (gene effect ≥ −0.20; *n* = 13,344). Box plots show genome-wide total exon and intron lengths per gene. Boxes indicate the interquartile range, center lines indicate medians, and whiskers extend to the most extreme values within 1.5 × the interquartile range; outliers are shown individually. Numbers indicate genes exceeding the displayed y-axis limits, representing 3.29% versus 7.17% for intron length (>200 kb) and 1.38% versus 2.16% for exon length (>12 kb) in essential versus non-essential genes, respectively. *P* values were determined by two-sided Welch’s *t*-test (intron length, *t* = −13.04, d.f. = 11,817.0; exon length, *t* = −6.05, d.f. = 7,172.8). **b**, Design of miniaturized essential gene cassettes (miniECs). v1 was intronless, v2 retained only the first intron, and v3 retained all introns; introns >1 kb were shortened by retaining approximately 500 bp at each end, whereas shorter introns were retained intact. Full-length (FL) cassettes retained the complete genomic interval. Colored arrowheads indicate qPCR primers targeting transgene-derived (red), endogenous (light blue) and total (light green) transcripts. **c**, Promoter-trap landing-pad strategy. A landing pad was inserted at chrX:119,878,057. Integration of promoterless payload donors placed RFP-P2A-BlasR under control of the resident EF1 promoter, enabling blasticidin selection of targeted integrants. **d–f**, RT-qPCR analysis of *AIFM1*, *RBMX2*, *MMGT1*, *HTATSF1* and *RBMX* following landing-pad integration of mock, v1, v2, v3 or FL constructs. Transcript levels were normalized to 18S rRNA. Transgene-derived (d), endogenous (e) and total (f) transcript levels were expressed relative to the FL construct (d) or mock control (e,f). Bars show mean ± s.d.; dots indicate individual biological replicates. Three independent biological replicates were assayed per group. Samples with undetermined Cq values were excluded from quantification and plotting. Numbers above bars indicate mean values.

To implement this strategy across the five essential genes, we generated four variants sharing identical minimal flanking boundaries, comprising 1.5–2 kb of the 5′ upstream region relative to the transcription start site (TSS) and 0.5–1 kb of the 3′ downstream region, but differing in their intronic architecture (Fig. 3b and Extended Data Table 4). Specifically, miniEC v1 was completely intronless (fusing exons 1 through N); miniEC v2 retained only the first intron, keeping those 1 kb or shorter intact while shortening longer ones to ∼1 kb by preserving ∼0.5 kb at both the 5′ and 3′ ends and deleting the interior; miniEC v3 retained all introns, applying the same size-reduction rule to every intron exceeding 1 kb; and a full-length (FL) construct preserved all native introns as a positive control. To distinguish transgene-derived transcripts from endogenous mRNAs by quantitative reverse transcription PCR (RT-qPCR), we replaced a native sequence in the 3′ untranslated region (UTR) of exon N (targeted by Endogenous-qPCR primers) with a synthetic Trans-qPCR tag, while retaining a 3′ UTR region (targeted by Total-qPCR primers) to measure combined expression levels (Extended Data Table 5).

To compare the transcriptional activity of the miniEC and FL constructs within an identical chromatin context with a single copy per cell, we established a CRISPR/Cas9-mediated landing-pad integration system (Fig. 3c). First, we integrated a landing-pad donor plasmid into a locus ∼10 Mb centromeric to the 20-Mb target region (chrX:119,878,057–119,878,058) via homologous recombination enhanced by gRNA/Cas9 cleavage and isolated a clonal puromycin-resistant founder line. The landing-pad cassette comprises an EF1 promoter, an *HBB* intron, a GFP-T2A-puromycin resistance gene (PuroR), a polyadenylation (pA) signal, and a synthetic gRNA/Cas9 target site. Notably, positioning the *HBB* intron between the EF1 promoter and the GFP-T2A-PuroR selection marker enabled its use as the left homology arm for subsequent cassette exchange with donor plasmids carrying a promoterless RFP-P2A-blasticidin S resistance gene (BlasR) cassette and a miniEC or FL construct downstream of the *HBB* intron. Because RFP-P2A-BlasR lacks an upstream promoter on the donor plasmid and can be expressed only upon precise homologous recombination downstream of the integrated EF1 promoter, this design minimized selection background from plasmids or random integrations. Using the single clonal founder line containing the landing pad, we co-transfected the landing-pad-targeting gRNA/Cas9 with each donor plasmid, selected stable integrants with blasticidin, and quantified transcript levels by RT-qPCR using the three primer sets described above (targeting the synthetic Trans-qPCR tag, the replaced native Endogenous-qPCR sequence, and the shared Total-qPCR region; Fig. 3b).

RT-qPCR analysis revealed a striking dependence of transgene expression on intronic architecture across all five essential genes (Fig. 3d–f). Using Trans-qPCR primers with expression normalized to the respective full-length (FL) controls, we found that the completely intronless miniEC v1 constructs exhibited negligible transcript levels (0.0033–0.046 relative to FL) across all five genes, demonstrating that native cDNA sequences alone are insufficient to drive robust expression from the endogenous promoters (Fig. 3d). Retaining a shortened first intron in miniEC v2 partially restored expression for all genes except *HTATSF1*. By contrast, miniEC v3 restored transgene expression to levels comparable to or slightly exceeding those of the FL constructs for *RBMX2*, *MMGT1*, *HTATSF1*, and *RBMX*, and reached 0.50 of the FL level for *AIFM1*. Notably, Endogenous-qPCR revealed that strong transgene expression from v2, v3, or FL was accompanied by a pronounced reduction in endogenous transcript levels for *RBMX*, consistent with negative autoregulation reported for RNA-binding splicing factors (Fig. 3e)^33^. Total-qPCR confirmed that miniEC v3 elevated combined transcript abundance to 1.6- to 2.4-fold above mock levels across all five genes (Fig. 3f), indicating that the miniEC v3 architecture supplies mRNA at levels comparable to endogenous expression even for *AIFM1*.

### Rescue of 20 Mb deletion by a 55.2-kb cluster

We next tested whether three-gene miniEC v3 clusters integrated at the landing pad could complement the deletion of the consecutive regions covering their three endogenous counterparts: ARM (*AIFM1*–*RBMX2*–*MMGT1*, Fig. 4a), RMH (*RBMX2*–*MMGT1*–*HTATSF1*, Fig. 4b), and MHR (*MMGT1*–*HTATSF1*–*RBMX*, Fig. 4c).

**Fig. 4.**
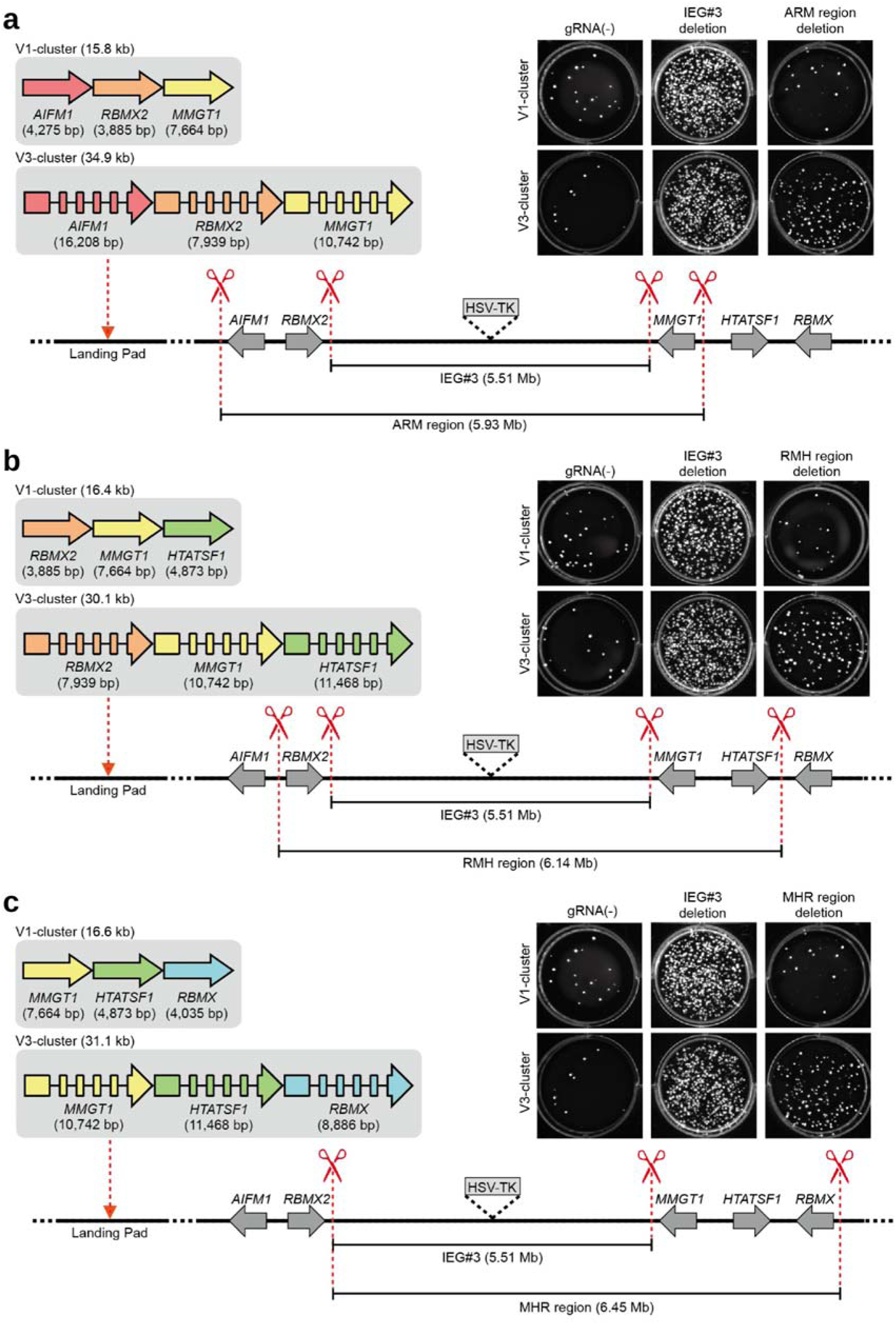
Functional rescue of genomic deletions encompassing multiple essential genes by clustered miniECs. **a–c**, Functional evaluation of three-gene miniEC clusters by positive/negative selection-assisted deletion of the corresponding endogenous genomic regions. v1 or v3 miniECs for each three-gene set were assembled in tandem and integrated into the landing pad before deletion of the corresponding endogenous region. The positive/negative selection cassette containing HSV-TK was located in IEG#3, enabling enrichment of deletion-bearing cells by ganciclovir selection. Three sgRNA conditions were tested: no sgRNA (sgRNA(−)), deletion of IEG#3 as a positive control for HSV-TK-mediated counterselection, and deletion of the endogenous genomic interval encompassing the corresponding three essential genes. Red scissors indicate sgRNA/Cas9 cleavage sites. Colony formation after ganciclovir selection is shown for v1 clusters (upper rows) and v3 clusters (lower rows). a, *AIFM1*–*RBMX2*–*MMGT1* (ARM) cluster. b, *RBMX2*–*MMGT1*–*HTATSF1* (RMH) cluster. c, *MMGT1*–*HTATSF1*–*RBMX* (MHR) cluster.

An intronless V1-cluster (15.8–16.6 kb) or intron-shortened V3-cluster (30.1–34.9 kb) was integrated into the landing pad using the same cassette-exchange strategy as shown in Fig. 3c. These engineered lines also carried an HSV-TK negative-selection cassette within IEG#3. To induce targeted chromosomal deletions, we introduced paired gRNAs flanking either IEG#3 alone (5.51 Mb; positive control for deletion efficiency) or the entire megabase-scale region encompassing the corresponding trio of essential genes: the ARM region (5.93 Mb), RMH region (6.14 Mb), or MHR region (6.45 Mb). Following ganciclovir counterselection, whereas gRNA (−) controls yielded only minimal background colonies, IEG#3 deletion produced abundant colonies in both V1- and V3-cluster lines, confirming comparable deletion efficiencies. Strikingly, upon deletion of the 5.93-Mb ARM, 6.14-Mb RMH, or 6.45-Mb MHR regions, V1-cluster lines failed to form colonies, whereas V3-cluster lines exhibited robust colony survival across all three configurations. Thus, compact ∼30–35 kb miniEC v3 clusters can functionally replace 5.9–6.5 Mb of native X-chromosomal sequence, including three essential genes and intervening megabase-scale intervals, to sustain cell viability.

Finally, we investigated whether a single cluster encompassing all five essential genes could functionally replace the entire 20.0-Mb target region (Fig. 5a). We assembled the Five-v3-cluster (55.2 kb), comprising all five miniEC v3 cassettes, and integrated it into the landing pad via cassette exchange. We then co-transfected paired gRNAs targeting the centromeric and telomeric boundaries of the 20.0-Mb region (chrX:129,996,266–150,004,236) to induce a single deletion encompassing all five endogenous essential gene loci and HSV-TK. Following ganciclovir counterselection, we isolated and expanded eight surviving clones (#1–#8). We performed genomic PCR genotyping using three primer pairs spanning the intact centromeric breakpoint, the intact telomeric breakpoint, and the predicted deletion junction (Fig. 5b). Three of the eight clones (#3, #6, and #8) lacked both intact boundary amplicons and yielded the expected deletion-junction band. To verify loss of the targeted genomic interval, we performed genomic PCR at 14 loci spaced at ∼2-Mb intervals across the 20-Mb target region and its flanking sequences (Fig. 5c). Whereas parental HCT116 cells yielded amplicons at all 14 loci, clones #3, #6, and #8 lacked amplification at all 10 internal loci while retaining amplicons at the four flanking loci, confirming complete loss of the 20.0-Mb genomic segment. Collectively, these results demonstrate that a compact 55.2-kb miniEC v3 cluster can substitute for a 20.0-Mb X-chromosomal region while maintaining cell viability.

**Fig. 5.**
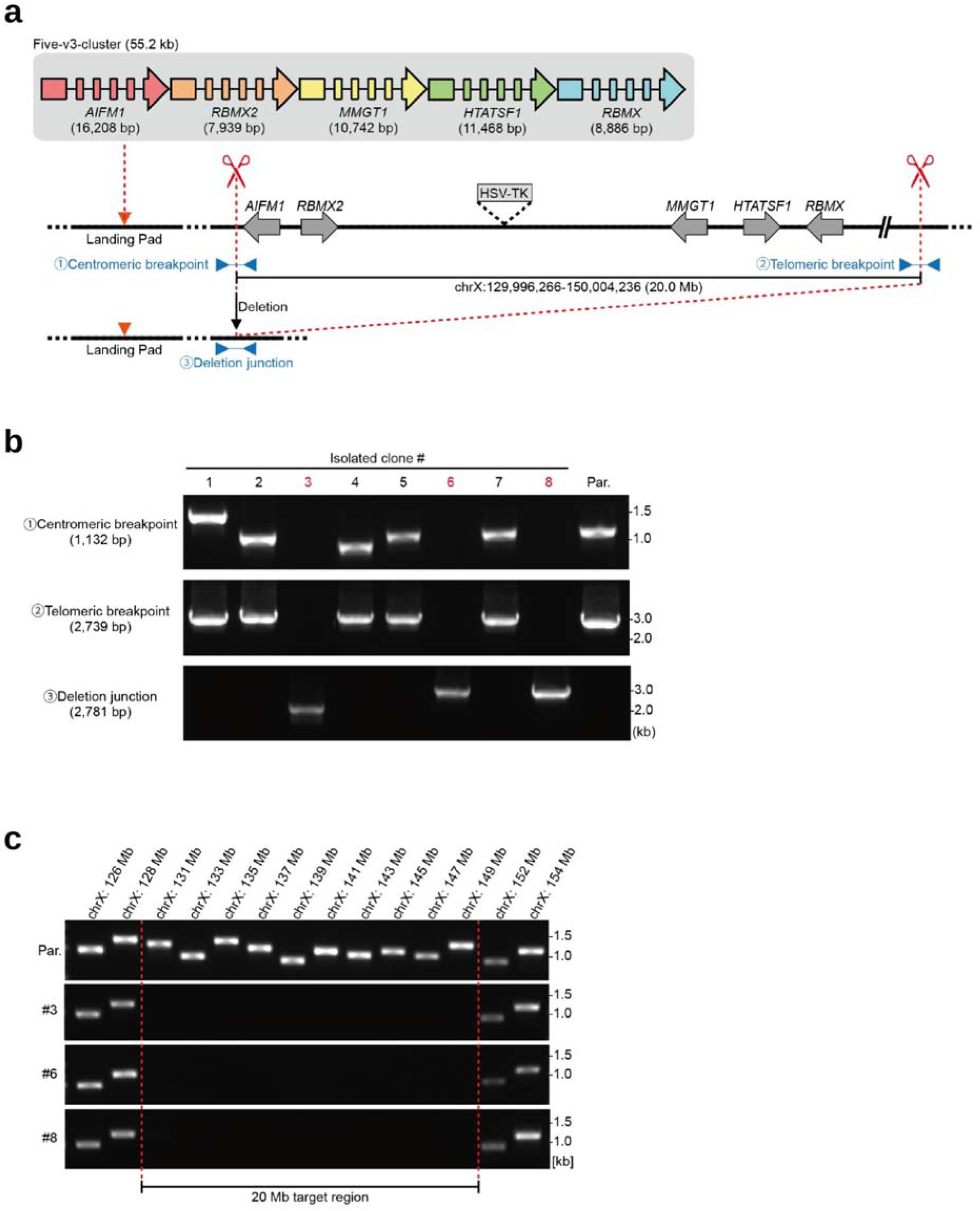
Rescue of a 20-Mb chromosome X deletion by a five-gene miniEC cluster. **a**, Schematic of the 20-Mb deletion experiment. A tandem cluster of five v3 miniECs (*AIFM1*, *RBMX2*, *MMGT1*, *HTATSF1* and *RBMX*) was integrated into the landing pad before deletion of chrX:129,996,266–150,004,236 (hg38; 20.0 Mb), encompassing the corresponding endogenous loci and the HSV-TK-containing positive/negative selection cassette located in IEG#3. Red scissors indicate the paired sgRNA/Cas9 cleavage sites used for deletion. Blue arrowheads indicate primers used to assay the centromeric breakpoint, telomeric breakpoint and deletion junction in b. **b**, PCR genotyping of eight colonies isolated after ganciclovir selection. Primer pairs and expected product sizes are indicated for each assay. Clones showing the expected PCR pattern for the 20-Mb deletion are highlighted in red. Par., parental HCT116 cells, were included as a control for amplification of the undeleted breakpoint regions. **c**, Tiling PCR across the deleted 20-Mb interval in the three selected clones (#3, #6 and #8), using primer pairs positioned at approximately 2-Mb intervals. Par., parental HCT116 cells included as a positive control for amplification at all tiling-PCR loci.

## Discussion

Here, we achieved a 360-fold reduction of a 20-megabase (20-Mb) locus on human chromosome X (∼0.6% of the human genome), consolidating its essential functions into five gene cassettes totaling 55.2 kb without compromising the viability of HCT116 cells. We excised 19.95 Mb of intervening sequences, removing 104 protein-coding genes and extensive non-coding regions. Although the intact human genome encodes complex genetic programs required for embryonic development, tissue differentiation, and physiological adaptation, the minimal sequence set defined here reflects only the elements required from this 20-Mb locus to support HCT116 cell proliferation under the culture conditions used in this study. Nonetheless, given that mammalian genomes harbor pervasive non-coding landscapes whose dispensability cannot be reliably predicted a priori, these results provide direct experimental proof that megabase-scale coding and non-coding intervals can be systematically excised while sustaining cell viability.

Achieving this scale of deterministic downsizing was challenging with existing screening tools and was enabled by the DEGES platform. Conventional genome-wide CRISPR knockout screens rely on introducing indels to interrogate open reading frames (ORFs), rendering tiling and no-gap screening impractical across the entire human genome, including its vast non-coding regions^34^. Recently, repeat-targeted prime editing coupled with recombinase-mediated genome scrambling^35^ and randomly integrated CRISPR-Cas3 deletion scanning^36^ enabled large-scale deletion scanning by inducing stochastic sub-megabase to megabase deletions across the human genome. However, because these approaches generate deletions at random genomic positions and are constrained by the statistical probability of avoiding essential genes over long intervals, they face inherent probabilistic limits in driving progressive, large-scale genome minimization. Although our locus-focused strategy requires targeting a defined genomic region rather than the entire genome simultaneously, establishing a deterministic platform capable of systematically executing megabase-scale deletions represents a critical advance toward rational genome minimization and genome-wide genome reconstruction. By evaluating essentiality across continuous genomic segments, DEGES enables annotation-independent essentiality mapping at the megabase scale. Although no essential non-coding elements were detected within the targeted 20-Mb region, DEGES should be suited to uncover such unexpected regulatory elements across other genomic loci. The finding that numerous biochemical marks mapped by initiatives such as the ENCODE project, including histone modifications and transcription factor binding sites, are dispensable for HCT116 survival and proliferation provides direct evidence that biochemical activity does not equate to cellular essentiality^8,37,38^.

Beyond mapping essential regions, rational compaction of essential gene loci themselves is critical for genome downsizing. Consistent with our bioinformatics analysis showing that human essential genes maintain shorter exons and introns than non-essential genes, relatively short 1.5–2-kb proximal promoter regions were sufficient to drive the expression of these five essential genes at levels comparable to those of the endogenous loci without requiring distal enhancers. By contrast, most introns remain highly amenable to downsizing. Specifically, while removing all introns in cDNA constructs caused severe transcriptional deficits, aligning with previous reports^39,40^, retaining only the first intron partially restored expression in most genes, consistent with intron-mediated enhancement (IME)^41^. Notably, inclusion of the full complement of introns in shortened form resulted in a substantially stronger recovery. Full-length native introns were unnecessary for four of the five essential genes, in which ∼1-kb mini-introns sufficed to sustain full-length expression levels (Fig. 3d–f). Conversely, *AIFM1*, which spans the longest transcriptional unit among the five, exhibited an approximately twofold reduction in mRNA levels with 1-kb mini-introns, indicating that further refinement of intron minimization rules will be needed for larger essential genes. Nevertheless, pairing compact proximal promoters with ∼1-kb mini-introns provides a practical design principle for downsizing essential genes during future genome minimization.

Rather than acting as isolated methods, DEGES mapping and essential gene compaction connect with gene clustering and targeted genomic integration to outline a prototype workflow for human genome downsizing. Scaling this workflow to the entire ∼3-gigabase (3-Gb) genome provides a conceptual framework for constructing a synthetic minimal human genome. At the genome-wide scale, downsizing will likely confront synthetic lethality between paralogous genes^42,43^ as well as essential distal enhancers^37,44^, precluding a uniform 360-fold reduction across every genomic locus. Conversely, our demonstration that essential genes from distinct loci can be clustered and remain functional upon integration at a landing pad raises the possibility of consolidating essential genes from multiple chromosomes onto a small number of synthetic chromosomes. Such chromosomal consolidation would permit the wholesale removal of massive repetitive and structural arrays, including centromeres and telomeres, on dispensable chromosomes. Depending on the balance of these constraints and compaction strategies, a ∼100-fold overall reduction becomes conceivable, which would yield a ∼30-Mb minimal human genome, which is comparable to roughly 2.5 times the total size of all 16 already-synthesized chromosomes in the *Saccharomyces cerevisiae* Sc2.0 project (∼12 Mb)^45^.

Whether the human genome can ultimately sustain such extensive compaction and chromosomal consolidation in cultured cells remains an open question, and this study provides an experimental starting point to address it^6,7^. As progressive genome minimization probes the genetic, structural, and regulatory limits of mammalian cells, identifying where and why compaction fails could uncover the core genomic architecture underlying human cellular function^10,46^. It could even unmask previously hidden roles of individual genes in complex mammalian processes, including epigenetic regulation, organelle homeostasis, and cellular signaling. More broadly, these megabase-scale deletion and cassette-replacement strategies extend beyond genome reduction to diverse genome re-engineering^47^. Installing tailored gene sets or synthetic circuits into streamlined loci will accelerate designer-cell engineering for regenerative medicine, cell therapy, and drug discovery^48,49^. For instance, libraries of human cells carrying defined multi-gene deletions (up to 104 genes here) could facilitate synthetic-lethality screening for anticancer target discovery^50^. By demonstrating the systematic reduction and re-engineering of megabase-scale DNA, this study paves the way for decoding human cellular biology and advancing therapeutic applications.

## Methods

### Cell culture

HCT116 (American Type Culture Collection, CCL-247) cells were cultured in McCoy’s 5A medium (Gibco) supplemented with 10% (vol/vol) fetal bovine serum (Gibco) and 100 U/mL penicillin and 100 μg/mL streptomycin (Gibco). Cells were maintained at 37 °C in a humidified atmosphere containing 5% CO on Nunclon Delta surface-treated cultureware (Thermo Fisher Scientific). For routine passaging, cells were washed with Dulbecco’s phosphate-buffered saline (DPBS; Nacalai Tesque) and dissociated using 0.2× TrypLE Select Enzyme (Thermo Fisher Scientific) diluted in DPBS. Cells were confirmed to be free of mycoplasma contamination using the MycoStrip Mycoplasma Detection Kit (InvivoGen, rep-mys-10). The cell line was obtained from the American Type Culture Collection. No further authentication was performed in this study.

### RNA sequencing

Total RNA was isolated from HCT116 cells with the RNeasy Mini Kit and on-column DNase I digestion with the RNase-Free DNase Set (Qiagen). Poly(A)^+^ RNA was enriched with the NEBNext Poly(A) mRNA Magnetic Isolation Module (New England Biolabs), and a strand-specific library was prepared with the SMARTer Stranded RNA-Seq Kit (Clontech) and sequenced on an Illumina NovaSeq 6000 (paired-end, 150 bp), yielding 103,646,767 read pairs from one biological sample. Library preparation and sequencing were performed by DNAFORM (Yokohama, Japan). The raw reads were processed with the nf-core/rnaseq pipeline 3.27.0 (Nextflow 26.04.6): adapters and low-quality bases were removed with fastp 1.3.6, leaving 102,675,456 read pairs; the trimmed reads were aligned to hg38 with STAR 2.7.11b in two-pass mode against a GENCODE release 47^27^ (basic) index, giving 95,724,313 uniquely mapped pairs (93.23%) and 5,049,892 pairs mapped to multiple loci (4.92%); and transcript abundances were estimated from the transcriptome alignments with Salmon 2.7.0 and summed to gene-level transcripts per million (TPM). Loci with TPM ≥ 1 were considered transcribed. TPM values for all loci in the region are given in Supplementary Table 1; a log coverage track for chrX:130,000,001–150,000,000 (both strands combined, pseudocount 1, bam2wig 1.6) is provided in Supplementary Data 1.

### Gene content of the target region

The target region was defined as chrX:130,000,001–150,000,000 (GRCh38). Genes overlapping the target region were identified using the gene-level annotation in GENCODE release 47^27^. Counts were restricted to loci lying entirely within the interval; the two loci that cross a boundary of the region, *BCORL1* and *EOLA2-DT*, are listed in Supplementary Table 1 but are not counted. Loci were grouped by GENCODE biotype into protein-coding, lncRNA, small RNA (microRNA, small nuclear RNA, small nucleolar RNA, miscellaneous RNA and ribosomal RNA), pseudogene and other categories; the number of loci in each category is given in Extended Data Table 1. Protein-coding loci were further annotated according to whether they had a MANE Select transcript (v1.4)^30^, determined by matching Ensembl transcript identifiers. All loci, including their biotype, genomic coordinates, strand, genomic span and MANE Select status, are listed in Supplementary Table 1.

### Repeat content of the target region

Repeat annotation for GRCh38 was taken from the UCSC rmskOutCurrent table (RepeatMasker 4.0.7 with the Dfam 2.0 library). Overlapping annotations within each repeat class were merged to avoid counting the same base more than once. Overall repeat coverage was calculated by merging annotations across all classes; therefore, it is lower than the sum of the class-specific coverage values when annotations from different classes overlap. All percentages were calculated against the effective length of the region, defined as the 19,950,000 bp of non-N sequence within the 20,000,000 bp. GC content was calculated over the same non-N bases. Transposable elements were defined as the LINE, SINE, LTR, DNA, Retroposon and RC (rolling-circle) repeat classes, with uncertain annotations (class names suffixed with a question mark) counted in the corresponding class.

### CRISPR dependency scores

Gene effect scores for HCT116 cells (DepMap ID ACH-000971) were obtained from the CRISPRGeneEffect.csv file of the DepMap Public 24Q4 release (Chronos gene effect; DepMap, Broad, 2024)^29^, accessed through the DepMap portal (https://depmap.org/portal/). DepMap gene symbols were matched to HGNC gene symbols and mapped to the genomic coordinates of MANE Select transcripts (v1.4; GRCh38); MANE Plus Clinical transcripts were excluded. Of the 109 protein-coding loci lying entirely within the target region, 69 had a gene effect score in HCT116; the remaining 40 were either absent from the DepMap gene set (*n* = 34) or not screened in HCT116 (*n* = 6), and have no available score. The six loci with the most negative gene effect in HCT116 were taken forward as candidate essential genes. Scores and coordinates are given in Supplementary Table 3.

### Exonic and intronic length of essential and non-essential genes

The total length of exons and introns was compared between essential and non-essential genes genome-wide. Each gene was represented by its single MANE Select transcript (v1.4; GRCh38)^30^; MANE Select status was assigned from the MANE_Select tag of the GENCODE release 47 basic annotation^27^, and MANE Plus Clinical transcripts were excluded. For each transcript, the total exonic length was calculated as the sum of the lengths of all exons, including untranslated regions, and the total intronic length as the genomic span of the transcript minus its total exonic length. Single-exon genes, whose intronic length is zero, were retained, so that each gene contributes one value per measure. The analysis included the 17,325 genes that had both a MANE Select transcript and an HCT116 gene effect score in DepMap Public 24Q4 (see CRISPR dependency scores).

Using a threshold informed by the DEGES assay, genes with a gene effect below −0.20 were classified as essential (*n* = 3,981), and the remainder as non-essential (*n* = 13,344). In the target region, the DEGES assay showed *AIFM1* (gene effect −0.279) to be essential and *ZNF280C* (−0.192) non-essential, and no scored locus in the region lies between them. The two groups were compared with a two-sided Welch’s *t*-test (total intronic length, *t* = −13.04, d.f. = 11,817.0, *P* = 1.4 × 10 ³ ; total exonic length, *t* = −6.05, d.f. = 7,172.8, *P* = 1.5 × 10 ). All calculations were performed with custom Python scripts (Python 3.12.1).

### General plasmid construction

*Escherichia coli* DH5α cells (Takara Bio) were generally used for plasmid cloning and propagation, whereas *E. coli* EPI300 cells (Lucigen) were used for CopyControl BAC-based plasmids. Unless otherwise indicated, DNA fragments used for plasmid construction were amplified by PCR from HCT116 genomic DNA or plasmids previously generated in our laboratory^51,52^ using PrimeSTAR LongSeq DNA Polymerase (Takara Bio), purified using the Zymoclean Gel DNA Recovery Kit (Zymo Research), and assembled into plasmid backbones using NEBuilder HiFi DNA Assembly Master Mix (New England Biolabs). pUC19 (NIPPON GENE), pBR322 (NIPPON GENE), pMW119 (NIPPON GENE) carrying the RepA E93G substitution, and a modified CopyControl BAC vector (originally provided by the laboratory of Jef D. Boeke) were used as plasmid backbones. The RepA E93G substitution introduced into pMW119, which carries a pSC101-derived origin of replication, has been reported to increase plasmid copy number^53^. Assembled plasmids were introduced into in-house-prepared chemically competent DH5α cells. CopyControl BAC-based plasmids were introduced into in-house-prepared EPI300 cells using either chemically competent or electrocompetent cells, as appropriate. For electroporation, cells were pulsed in 1-mm-gap cuvettes at 1.8 kV, 25 μF, and 200 Ω. Following transformation, individual colonies were selected on LB agar containing 50 μg/mL ampicillin and inoculated into LB medium containing the same antibiotic. Plasmid DNA was purified using EconoSpin columns (Epoch Life Science), QIAGEN-tip 20, or QIAGEN-tip 100 columns (Qiagen), as appropriate. EPI300 cells carrying CopyControl BAC plasmids were cultured overnight in LB medium supplemented with 1× CopyControl Induction Solution (Lucigen) before plasmid DNA purification. Primer sequences used for plasmid construction are provided in Supplementary Table 4.

### Landing pad donor plasmids

The landing pad donor plasmid consisted of a landing pad cassette flanked by an 899-bp 5′ homology arm (chrX:119,877,159–119,878,057; hg38) and an 803-bp 3′ homology arm (chrX:119,878,058–119,878,860; hg38). The landing pad cassette contained an EF1 promoter, an intron-containing *HBB* genomic fragment, a GFP-T2A-PuroR encoding sequence, an SV40 poly(A) signal, and a single-guide RNA (sgRNA)/Cas9 target site. The sgRNA/Cas9 target site was incorporated to enable subsequent targeted integration into the landing pad. The constructed landing pad donor plasmid is listed in Supplementary Table 5. Its annotated sequence is provided as a GenBank (.gb) file in Supplementary Data 2.

### Miniaturized essential gene cassette (miniEC) plasmids

Several miniEC architectures (v1–v3) were designed based on the reference transcript structure of each essential gene. Gene structures and exon–intron boundaries were defined according to the RefSeq transcripts listed in Extended Data Table 3. Each miniEC contained approximately 1.5–2 kb of genomic sequence upstream of the transcription start site (TSS), the endogenous 5′ untranslated region (5′ UTR), the protein-coding region together with intronic sequences as defined below, a 3′ UTR derived from the endogenous locus, and approximately 0.5–1 kb of genomic sequence downstream of the poly(A) cleavage site. The three versions differed in intron retention. Version 1 (v1) was intronless. Version 2 (v2) retained the first intron while the remaining introns were removed. First introns ≤1 kb were retained in their entirety, whereas longer first introns were compressed by retaining approximately 500 bp from both the 5′ and 3′ ends and removing the intervening sequence. Version 3 (v3) retained all introns; introns ≤1 kb were retained in their entirety, whereas longer introns were compressed in the same manner. The exact boundaries of the retained intronic sequences were adjusted where necessary to facilitate primer design and PCR amplification. To distinguish miniEC-derived transcripts from endogenous transcripts by RT-qPCR, two synthetic 5-bp sequence substitution (forming the

Trans-qPCR tag) were introduced into the 3′ UTR at the primer-binding sites. Each tag was designed to differ from the corresponding endogenous 5-bp sequence at all five nucleotide positions (Hamming distance = 5). The genomic coordinates and sequences of the primer-binding regions, including the corresponding endogenous and synthetic sequences, are provided in Extended Data Table 5. The plasmids constructed in this section are listed in Supplementary Table 5. Their annotated sequences are provided as GenBank (.gb) files in Supplementary Data 2. The size of each miniEC (in bp) is provided in Extended Data Table 4.

### Full-length *AIFM1* payload plasmid

Because of its large size (∼38 kb), the full-length *AIFM1* payload was assembled sequentially in a CopyControl BAC backbone. The *AIFM1* genomic region was divided into approximately 10-kb fragments, which were amplified using PrimeSTAR LongSeq DNA Polymerase and sequentially assembled into the linearized BAC backbone using NEBuilder HiFi DNA Assembly. An AsiSI (New England Biolabs) restriction site was introduced through the amplification primer to enable iterative plasmid linearization and insertion of subsequent fragments. At each assembly step, the residual AsiSI-derived sequence at the junction was removed by Gibson Deletion^54^, while a new AsiSI restriction site was introduced for the next round of assembly. The constructed plasmid is listed in Supplementary Table 5, and its annotated sequence is provided as a GenBank (.gb) file in Supplementary Data 2.

### Multi-gene miniEC payload plasmids

Multi-gene miniEC payload plasmids were constructed using the same AsiSI-mediated sequential assembly strategy described above. For the five-gene cluster, five v3 miniECs were assembled in tandem in the same transcriptional orientation into a CopyControl BAC backbone in the following order: *AIFM1*, *RBMX2*, *MMGT1*, *HTATSF1*, and *RBMX*. In addition, three-gene clusters containing *AIFM1*-*RBMX2*-*MMGT1*, *RBMX2*-*MMGT1*-*HTATSF1*, or *MMGT1*-*HTATSF1*-*RBMX* were constructed in a pBR322 backbone, with all miniECs arranged in the same transcriptional orientation. The miniECs were sequentially inserted into the respective backbones in the indicated order. The constructed multi-gene miniEC donor plasmids are listed in Supplementary Table 5. Their annotated sequences are provided as GenBank (.gb) files in Supplementary Data 2.

### sgRNA design and sgRNA/Cas9 expression plasmids

sgRNA target sequences for the genomic loci of interest were designed using CRISPRdirect^55^. sgRNA/Cas9 expression plasmids were constructed using pX330 (Addgene plasmid #42230)^56^. The plasmid was digested with BbsI (New England Biolabs), and annealed oligonucleotides encoding the sgRNA target sequences were ligated into the digested plasmid using the Ligation-Convenience Kit (NIPPON GENE). All sgRNA target sequences, corresponding genomic coordinates, and PAM sequences are provided in Supplementary Table 6.

### Transfection

Cells were seeded the day before transfection at the densities specified in the respective experimental sections. Plasmid DNA and FuGENE HD (Promega) were mixed in Opti-MEM I Reduced Serum Medium (Thermo Fisher Scientific) according to the manufacturer’s protocol, and the resulting transfection mixture was added to the culture medium in each well.

### Genomic DNA extraction and genotyping PCR

Genomic DNA was isolated using the Monarch Genomic DNA Purification Kit (New England Biolabs) according to the manufacturer’s protocol and adjusted to 10 ng/μL. Genomic regions of interest were amplified by PCR using PrimeSTAR LongSeq DNA Polymerase (Takara Bio) and locus-specific primer pairs. For Sanger sequencing, PCR products were resolved by agarose gel electrophoresis as described below, purified using the Zymoclean Gel DNA Recovery Kit (Zymo Research) and eluted in 10 μL. Primer sequences are provided in Supplementary Table 7.

### DEGES (Dynamic Evaluation of Genome Essentiality for Cell Survival)

HCT116 cells were seeded in 24-well plates at 5 × 10^4^ cells per well and co-transfected with two sgRNA/Cas9 expression plasmids (250 ng each) targeting genomic sites flanking the region to be evaluated, using 1.5 μL of FuGENE HD Transfection Reagent (Promega) per well according to the manufacturer’s instructions. Cells were passaged every 3 days, and genomic DNA was isolated as described above at 5, 8, 11, 14, 17 and 20 days after transfection, designated days 0, 3, 6, 9, 12 and 15 of the assay; day 0 served as the calibrator for relative quantification, by which time editing was complete. The relative abundance of the deletion junction (DEGES score) was quantified by qPCR using a primer pair spanning the expected junction and normalized to the *RPS4X* locus, a single-copy locus on the X chromosome outside the deleted region. qPCR was performed with AmpSure Universal SYBR Green qPCR Master Mix (Thermo Fisher Scientific, A66732) on a LightCycler PRO System (Roche) in LightCycler 480 Multiwell Plate 384 plates (Roche). Each 20 μL reaction contained 1× master mix, 400 nM of each primer and 10 ng of genomic DNA. Thermal cycling consisted of enzyme activation at 95 °C for 2 min, followed by 45 cycles of 95 °C for 10 s and 65 °C for 60 s, and a melting-curve analysis. The annealing/extension temperature was raised above the manufacturer’s recommendation (60 °C) to ensure junction-specific amplification. Cq values were determined by the second-derivative maximum method. Each DNA sample was analyzed in four technical replicates, as recommended by the master-mix manufacturer, and the assay was performed in three biological replicates, each originating from an independent transfection and maintained as an independent culture thereafter. Data are presented as the mean ± s.d. Junction abundance was expressed relative to day 0 using the 2^−ΔΔCq^ method^57^. A progressive decrease in junction abundance over time indicates depletion of cells carrying the deletion, consistent with the target region being required for cell proliferation or survival. In total, 11 regions were evaluated: the five essential gene loci (*AIFM1*, *RBMX2*, *MMGT1*, *HTATSF1* and *RBMX*), and the six inter-essential-gene (IEG) regions (IEG#1 to IEG#6), including the non-essential *ZNF280C* locus designated as IEG#2. One pair of sgRNAs was used for each region. sgRNA target sites and qPCR primer sequences are provided in Supplementary Tables 6 and 8, respectively.

### Positive/negative selection cassette donor plasmids

Positive/negative selection cassette donor plasmids were constructed for knock-in into each IEG region. Each donor plasmid contained an EF1 promoter-HSV-TK-T2A-HygR-SV40 poly(A) signal expression cassette flanked by 5′ and 3′ homology arms of approximately 800 bp each, corresponding to the respective target locus. The HSV-TK used in this cassette was the previously described SR39 variant^58^. The constructed plasmids are listed in Supplementary Table 5, and their annotated sequences are provided as GenBank (.gb) files in Supplementary Data 2.

### Target region deletion by positive/negative selection

Using the donor plasmids described above, the positive/negative selection cassette was inserted into each IEG region by CRISPR/Cas9-mediated homologous recombination. HCT116 cells were seeded in 12-well plates at 1 × 10^5^ cells per well and transfected with 100 ng of a donor plasmid and 900 ng of an sgRNA/Cas9 expression plasmid using 3.0 μL of FuGENE HD per well. At 3 days after transfection, cells were subjected to selection with 100 μg/mL hygromycin B (FUJIFILM), followed by clonal isolation. To delete each target region, positive/negative selection cassette-integrated cells seeded in 12-well plates at 1 × 10^5^ cells per well were transfected with equal amounts of two sgRNA/Cas9 expression plasmids (500 ng each) targeting genomic sites flanking the target region using 3.0 μL of FuGENE HD per well. In addition to deleting individual IEG regions in parental-background cells, the same paired-gRNA-mediated deletion and ganciclovir selection procedure was applied to IEG#3-cassette-integrated cell lines carrying landing-pad-integrated multi-gene miniEC clusters. These experiments were designed to excise three-gene-containing regions (ARM, 5.93 Mb; RMH, 6.14 Mb; and MHR, 6.45 Mb), with deletion of IEG#3 alone (5.51 Mb) serving as a positive control, or to excise the entire 20.0-Mb target region (chrX:129,996,266–150,004,236). At 5 days after transfection, 5 × 10^4^ cells were seeded per dish in separate dishes for colony staining or clonal isolation and subjected to selection with 10 μM ganciclovir (FUJIFILM) for 12 days. Colonies were then either stained with a solution containing approximately 50% (vol/vol) ethanol (FUJIFILM) and 100 μg/mL ethidium bromide (NIPPON GENE) in Milli-Q water or picked and expanded to establish clonal cell lines. Clones carrying the intended deletion were identified by PCR amplification of the expected deletion junction. The resulting deletion-junction PCR products were verified by Sanger sequencing. The sgRNAs used for knock-in of the positive/negative selection cassette and the sgRNA pairs used for deletion, with their target sequences and genomic coordinates, are provided in Supplementary Table 6. Primer sequences used for deletion-junction PCR, and Sanger sequencing are provided in Supplementary Table 7.

### Agarose gel electrophoresis

PCR products were separated by electrophoresis on 1% Agarose S (NIPPON GENE) gels containing 0.2 μg/mL ethidium bromide, prepared in 1× TAE buffer (40 mM Tris base (Nacalai Tesque), 20 mM acetic acid (FUJIFILM), and 1 mM EDTA prepared from a 0.5 M EDTA stock solution, pH 8.0 (Nacalai Tesque)), and run at 250 V for 20 min. Depending on the expected amplicon size, the 100 bp DNA Ladder (New England Biolabs, N3231), the 1 kb DNA Ladder (New England Biolabs, N3232) or the Quick-Load 1 kb Extend DNA Ladder (New England Biolabs, N3239) was used as a size marker. Gels were imaged on a printgraph gel imaging system (ATTO).

### Establishment of landing pad cell lines

HCT116 cells carrying the positive/negative selection cassette in IEG#3 were seeded in a 12-well plate at 1 × 10^5^ cells per well and transfected with 100 ng of the landing pad donor plasmid and 900 ng of an sgRNA/Cas9 expression plasmid targeting the landing pad integration site on chromosome X (chrX:119,878,052–119,878,074; hg38) using 3.0 μL of FuGENE HD per well. At 3 days after transfection, cells were subjected to selection with 1 μg/mL puromycin dihydrochloride (Nacalai Tesque). A puromycin-resistant clone was isolated by colony picking.

### Payload integration into the landing pad

Landing pad cells were seeded in 24-well plates at 5 × 10^4^ cells per well and transfected with 100 ng of a donor plasmid carrying the indicated payload cassette (a miniEC, a full-length (FL) gene cassette, a three-miniEC cluster, or the five-miniEC cluster), together with 400 ng of the sgRNA/Cas9 expression plasmid targeting the landing pad, using 1.5 μL of FuGENE HD per well. At 4 days after transfection, cells were subjected to selection with 5 μg/mL blasticidin S hydrochloride (Kaken Pharmaceutical). The payload cassettes were designed to confer blasticidin resistance upon integration into the landing pad, thereby enriching for cells carrying the intended integration. Surviving cells were maintained as bulk populations without clonal isolation for at least 2 weeks to allow dilution of residual non-integrated donor plasmids through cell proliferation, thereby reducing expression of payload-encoded genes from non-integrated plasmids before downstream analyses, including RNA extraction.

### RNA extraction and RT-qPCR

Total RNA was isolated from payload-integrated cells using the RNeasy Mini Kit with on-column DNase I digestion using the RNase-Free DNase Set. One microgram of total RNA was reverse-transcribed using the PrimeScript RT Reagent Kit with gDNA Eraser (Takara Bio) according to the manufacturer’s protocol. The resulting cDNA was brought to a final volume of 100 μL, corresponding to 10 ng RNA equivalents per μL, and kept as a stock; immediately before qPCR, an aliquot of this stock was diluted 20-fold with nuclease-free water to 0.5 ng RNA equivalents per μL. RT-qPCR was performed using AmpSure Universal SYBR Green qPCR Master Mix on a LightCycler PRO System in 384-well plates. Reactions were performed in a total volume of 10 μL containing 1× qPCR master mix, 0.2 μM each primer, and 0.5 μL of diluted cDNA, corresponding to 0.25 ng of input RNA. Thermal cycling conditions were 95 °C for 10 min, followed by 45 cycles of 95 °C for 10 s and 65 °C for 20 s, followed by melting-curve analysis. Each cDNA sample was analyzed in four technical replicates, and the assay was performed in three biological replicates. Data are presented as the mean ± s.d. Relative gene expression was calculated using the 2^−ΔΔCq^ method, with 18S rRNA as the reference gene and the corresponding control sample from each independent experiment as the calibrator. Specifically, parental landing-pad cells without payload integration (mock) served as the negative control and reference for endogenous and total RT–qPCR analyses, whereas cells carrying the corresponding full-length (FL) construct served as the reference for each transgene-specific (Trans-qPCR) analysis. Cq values were determined by the second-derivative maximum method. qPCR primer sequences are provided in Supplementary Table 8.

### Sequencing analysis

The sequences of PCR products spanning deletion-junctions and constructed plasmids were verified by Sanger sequencing or Nanopore sequencing. For Sanger sequencing, sequencing reactions were performed using the QuantumDye Terminator v3.1 Cycle Sequencing Kit (SureFire Biosciences), and the products were analyzed on a 3730xl DNA Analyzer (Applied Biosystems). The resulting sequences were compared with the expected sequences using SnapGene software (version 5.0.8; from Dotmatics, available at snapgene.com). For Nanopore sequencing, sequencing libraries were prepared using the Rapid Barcoding Kit 96 V14 (SQK-RBK114.96) and sequenced on a MinION Mk1D device using an R10.4.1 flow cell (FLO-MIN114; all from Oxford Nanopore Technologies). Base calling and demultiplexing were performed in MinKNOW (version 25.09.16) using the super-accurate (sup) base-calling model. De novo assembly and comparison with the expected reference sequences were performed using the EPI2ME wf-clone-validation workflow (version 1.8.0), with the approximate size of each construct specified per sample (--approx_size) and all other parameters left at their default values. For both methods, clones were considered correct when the determined sequence matched the expected sequence over the full length of the construct, with the exception of variants also present in the endogenous sequence, which were accepted. Primer sequences used for Sanger sequencing are listed in Supplementary Table 7.

### Statistics and reproducibility

Statistical tests were used only to compare total exonic and intronic lengths between essential and non-essential genes; the test used, the exact *n* of each group and the two-sided *P* values are given under “Exonic and intronic length of essential and non-essential genes” above. All other quantitative data are reported as descriptive statistics. The RNA sequencing analysis used a single poly(A)^+^ library prepared from one biological sample (*n* = 1), without biological or technical replication, and the resulting expression values are used descriptively only. For both the DEGES and RT-qPCR assays, each biological replicate represents an independent transfection that was maintained as an independent culture thereafter, and the four technical replicates of each sample were averaged at the Cq level before relative quantification. Data are presented as the mean ± s.d. of three biological replicates (*n* = 3); the exact *n* is stated in the corresponding figure legends. No data were excluded from the analyses, except that individual RT-qPCR samples with undetermined Cq values were omitted from relative quantification and plotting, as noted in the corresponding figure legend.

### Use of large language models

Large language models (Claude, Anthropic; ChatGPT, OpenAI) were used to assist with bioinformatic analyses and to edit the English text of the manuscript. All outputs were verified by the authors. These models were not used to generate or interpret experimental data.

## Materials availability

Plasmids and engineered cell lines generated in this study are available from the corresponding author upon reasonable request under a material transfer agreement.

## Acknowledgements

We thank the previous and current members of the Yasunori Aizawa Laboratory for their valuable discussions and the Bioscience Center at Institute of Science Tokyo for the DNA sequencing analysis. H.K. expresses sincere thanks to the Education Academy of Computational Life Sciences (ACLS) for their educational and financial support.

## Funding statement

This work is supported by JST CREST “Large-scale genome synthesis and cell programming” (Grant Number: JPMJCR18S5) to Y.A. and Project Research of Kanagawa Institute of Industrial Science and Technology (KISTEC) to T.A., H.K. and Y.A.

## Author contributions

T.A., H.K., T.O. and Y.A. developed the concept. T.A. and H.K. performed experiments and analyzed data with help from N.E., R.U., H.H., Y.M., R.Y., H.Y., T.O. and S.Y. T.A., H.K. and Y.A. wrote the manuscript. All authors discussed the results and approved the manuscript.

## Competing interests

Y.A. is a co-founder of Logomix, Inc., and T.O. is an employee of Logomix, Inc. Y.A., H.Y., T.A. and H.K. are named inventors on patents and patent applications related to this study filed by Logomix, Inc. and the Kanagawa Institute of Industrial Science and Technology. The remaining authors declare no competing interests.

## Additional Information

Supplementary Information is available for this paper.

Correspondence and requests for materials should be addressed to Yasunori Aizawa.

## Data availability

Raw RNA-seq data have been deposited in the NCBI Sequence Read Archive (SRA) under BioProject accession PRJNA1560792 (run SRR41708003). The annotated plasmid sequences constructed in this study are provided as GenBank (.gb) files in Supplementary Data 2.

## Code availability

Custom scripts used for bioinformatic analyses in this study are available at https://github.com/Taichi-Akase/HGD.

---

**Extended Data Fig. 1.**
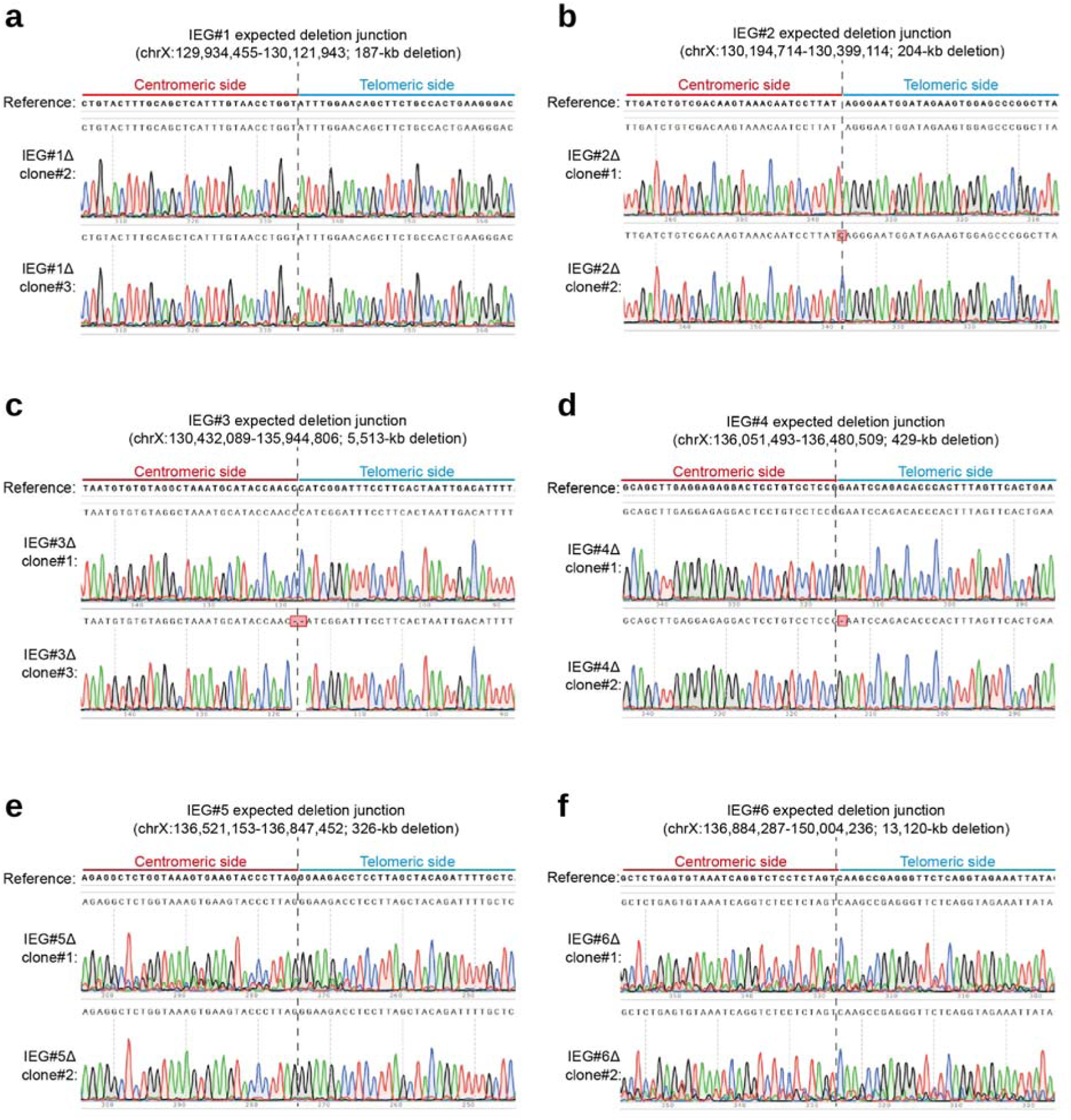
Sanger sequencing validation of deletion junctions in IEG-deleted clones. **a–f**, Sequence validation of deletion junctions in clones obtained following positive/negative selection cassette-assisted deletion of IEG#1–IEG#6 and ganciclovir selection: a, IEG#1; b, IEG#2; c, IEG#3; d, IEG#4; e, IEG#5; f, IEG#6. For each panel, the predicted deletion-junction sequence based on the reference genome sequence is shown in the top row, followed by Sanger sequencing chromatograms from two independently isolated clones. The predicted deletion junction is indicated by a dashed line. Sequences on the centromeric and telomeric sides of the junction are indicated in red and light blue, respectively. Red boxes highlight small insertions or deletions at the repair junctions.

**Extended Data Table 1.** Number of GENCODE genes in chrX:130,000,001–150,000,000 (hg38). Gene loci from GENCODE release 47 (basic). Loci entirely within the target region. Two breakpoint-spanning loci are excluded. Parentheses indicate small RNA subtotals.

| **Gene class** | **Gene subclass** | **Gene count** |
|---|---|---|
| protein-coding |  | 109 |
| lncRNA |  | 96 |
| small RNA |  | 69 |
|  | miRNA | (38) |
|  | snRNA | (13) |
|  | misc_RNA | (12) |
|  | snoRNA | (5) |
|  | rRNA | (1) |
| pseudogene |  | 115 |
| other |  | 2 |
| ALL |  | 391 |

**Extended Data Table 2.** Repeat content in chrX:130,000,001–150,000,000 (hg38). **a,** Includes retroposons, rolling-circle (RC) elements and elements of uncertain classification. TE, transposable element. b, Includes small RNA and unclassified repeats. Repeat annotations are from UCSC rmskOutCurrent (RepeatMasker 4.0.7; Dfam 2.0) for hg38. Percentages are calculated relative to the non-N sequence length: 19,950,000 bp (target region). Overlapping annotations were merged within each class.

| **Repeat class** | **Elements (n)** | **Target region (bp)** | **Target region (%)** |
|---|---|---|---|
| LINE | 14647 | 6960436 | 34.89 |
| LTR | 5662 | 2489557 | 12.48 |
| SINE | 9861 | 2096401 | 10.51 |
| DNA | 3917 | 861806 | 4.32 |
| Other TE<sup>a</sup> | 183 | 47759 | 0.24 |
| Simple repeat | 4005 | 192115 | 0.96 |
| Low complexity | 510 | 32345 | 0.16 |
| Satellite | 5 | 2212 | 0.01 |
| Other<sup>b</sup> | 147 | 22142 | 0.11 |
| Total (all repeats) |  | 12681878 | 63.57 |
| Total (transposable elements) |  | 12433456 | 62.32 |

**Extended Data Table 3.** Reference transcripts of the five essential genes in chrX:130,000,001–150,000,000 (hg38). a, RefSeq transcript used to define the exon–intron structure of each miniEC. b, Whether the RefSeq and Ensembl transcripts form a MANE Select pair (release 1.4). The reference transcript used here is not the MANE Select transcript for *HTATSF1*.

| **Gene** | ***AIFM1*** | ***RBMX2*** | ***MMGT1*** | ***HTATSF1*** | ***RBMX*** |
|---|---|---|---|---|---|
| Reference transcript<sup>a</sup> | NM_004208.4 | NM_016024.4 | NM_173470.3 | NM_001163280.2 | NM_002139.4 |
| Ensembl transcript | ENST00000287295.8 | ENST00000305536.11 | ENST00000305963.3 | - | ENST00000320676.11 |
| MANE Select<sup>b</sup> | yes | yes | yes | no | yes |
| HGNC ID | HGNC:8768 | HGNC:24282 | HGNC:28100 | HGNC:5276 | HGNC:9910 |
| NCBI Gene ID | 9131 | 51634 | 93380 | 27336 | 27316 |
| Ensembl gene ID | ENSG00000156709 | ENSG00000134597 | ENSG00000169446 | ENSG00000102241 | ENSG00000147274 |
| Full gene name | apoptosis inducing factor mitochondria associated 1 | RNA binding motif protein X-linked 2 | membrane magnesium transporter 1 | HIV-1 Tat specific factor 1 | RNA binding motif protein X-linked |
| Chromosome | chrX | chrX | chrX | chrX | chrX |
| Start (hg38) | 130129362 | 130401987 | 135960588 | 136497229 | 136873461 |
| End (hg38) | 130165841 | 130413656 | 135973988 | 136512346 | 136880725 |
| Strand | - | + | - | + | - |
| Cytoband | Xq26.1 | Xq26.1 | Xq26.3 | Xq26.3 | Xq26.3 |

**Extended Data Table 4.** Length of the miniEC cassettes. miniEC v1 is intronless, v2 retains intron 1 only and v3 retains every intron. Full-length spans the entire locus, from the promoter-containing region to the end of the transcription termination region. All four designs carry the two 5-bp Trans-qPCR tags in the 3′ UTR.

| **Gene** | **Design** | **Plasmid** | **Reference transcript** | **Total cassette length (bp)** | **Promoter region (bp)** | **Total exon length (bp)** | **Total intron length (bp)** | **Termination region (bp)** | **% of full-length** |
|---|---|---|---|---|---|---|---|---|---|
| *AIFM1* | miniEC v1 | pAIFM1_v1 | NM_004208.4 | 4275 | 1553 | 2222 | 0 | 500 | 11.1 |
| *AIFM1* | miniEC v2 | pAIFM1_v2 | NM_004208.4 | 5275 | 1553 | 2222 | 1000 | 500 | 13.7 |
| *AIFM1* | miniEC v3 | pAIFM1_v3 | NM_004208.4 | 16208 | 1553 | 2222 | 11933 | 500 | 42.1 |
| *AIFM1* | Full-length | pAIFM1_FL | NM_004208.4 | 38533 | 1553 | 2222 | 34258 | 500 | 100.0 |
| *RBMX2* | miniEC v1 | pRBMX2_v1 | NM_016024.4 | 3885 | 1500 | 1823 | 0 | 562 | 28.3 |
| *RBMX2* | miniEC v2 | pRBMX2_v2 | NM_016024.4 | 4102 | 1500 | 1823 | 217 | 562 | 29.9 |
| *RBMX2* | miniEC v3 | pRBMX2_v3 | NM_016024.4 | 7939 | 1500 | 1823 | 4054 | 562 | 57.8 |
| *RBMX2* | Full-length | pRBMX2_FL | NM_016024.4 | 13732 | 1500 | 1823 | 9847 | 562 | 100.0 |
| *MMGT1* | miniEC v1 | pMMGT1_v1 | NM_173470.3 | 7664 | 1701 | 5145 | 0 | 818 | 48.1 |
| *MMGT1* | miniEC v2 | pMMGT1_v2 | NM_173470.3 | 8664 | 1701 | 5145 | 1000 | 818 | 54.4 |
| *MMGT1* | miniEC v3 | pMMGT1_v3 | NM_173470.3 | 10742 | 1701 | 5145 | 3078 | 818 | 67.5 |
| *MMGT1* | Full-length | pMMGT1_FL | NM_173470.3 | 15920 | 1701 | 5145 | 8256 | 818 | 100.0 |
| *HTATSF1* | miniEC v1 | pHTATSF1_v1 | NM_001163280.2 | 4873 | 1500 | 2873 | 0 | 500 | 28.5 |
| *HTATSF1* | miniEC v2 | pHTATSF1_v2 | NM_001163280.2 | 5057 | 1500 | 2873 | 184 | 500 | 29.5 |
| *HTATSF1* | miniEC v3 | pHTATSF1_v3 | NM_001163280.2 | 11468 | 1500 | 2873 | 6595 | 500 | 67.0 |
| *HTATSF1* | Full-length | pHTATSF1_FL | NM_001163280.2 | 17118 | 1500 | 2873 | 12245 | 500 | 100.0 |
| *RBMX* | miniEC v1 | pRBMX_v1 | NM_002139.4 | 4035 | 1523 | 2012 | 0 | 500 | 43.4 |
| *RBMX* | miniEC v2 | pRBMX_v2 | NM_002139.4 | 5035 | 1523 | 2012 | 1000 | 500 | 54.2 |
| *RBMX* | miniEC v3 | pRBMX_v3 | NM_002139.4 | 8886 | 1523 | 2012 | 4851 | 500 | 95.7 |
| *RBMX* | Full-length | pRBMX_FL | NM_002139.4 | 9288 | 1523 | 2012 | 5253 | 500 | 100.0 |

**Extended Data Table 5.**
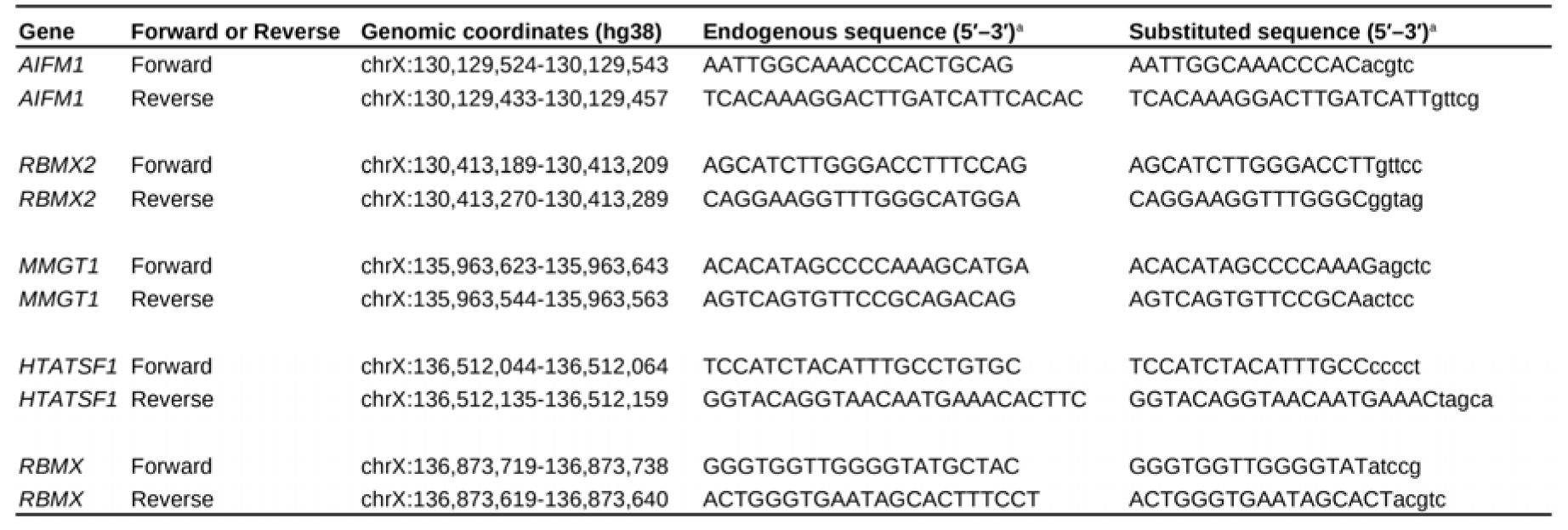
Synthetic Trans-qPCR tags introduced into the 3′ UTR of each construct. a, The five substituted bases are shown in lower case and differ from the endogenous sequence at every position.

